# Exponential Antigen Release from Microparticles Mimics Natural Infection Kinetics and Drives Potent Immune Amplification

**DOI:** 10.64898/2026.12.16.774597

**Authors:** Alyssa A. Kunkel, Emily M. Henrich, Marina H. Yu, Ruhi Rachakonda, Tyler P. Graf, Bian Jang, Chia-Chien Hsu, Katherine H. Chen, Kevin J. McHugh

## Abstract

Despite the broad clinical success of global immunization programs, infectious diseases still cause approximately 14 million deaths annually, largely due to insufficiently protective vaccines and logistical barriers to vaccine access. Studies using pumps and multi-injection sequences have shown that mimicking the exponential antigen kinetics of infections significantly enhances immunogenicity; however, those administration methods are infeasible to implement in areas with the greatest disease burden. Here, we show the development and characterization of a microparticle-based antigen delivery platform, termed PULSED with Exponential Release Kinetics (PERK), that mimics the exponential antigen kinetics of infections to drive a potent immune response. A single injection of PERK microparticles elicited antibody titers that were approximately 1,200-fold higher than one soluble antigen injection and approximately 50-fold higher than two soluble injections. Further, we observed that PERK increased germinal center formation, germinal center B cells, antigen-specific B cells, antigen cross-presentation, and memory cell populations in lymph nodes. These results demonstrate the ability to leverage temporal adjuvancy in a clinically relevant format, providing a potential opportunity to enhance vaccine potency and accessibility.

## Main

Vaccination continues to serve as one of the most effective disease-fighting strategies, preventing an estimated 3-5 million deaths each year.^1^ Despite this success, infectious diseases still cause 14 million deaths annually.^2–4^ These deaths are overwhelmingly concentrated in low- and middle-income countries (LMICs) and can largely be attributed to a lack of potent vaccines against high-mortality pathogens and the logistical burdens hindering vaccine accessibility in low-resource settings. There are no commercially available vaccines for HIV/AIDS, Hepatitis C, and many other diseases, and some of the available vaccines, such as those for malaria, tuberculosis, dengue, and respiratory syncytial virus, lack the ability to reliably confer long-lived sterilizing immunity. Additionally, many vaccinations require multiple intramuscular injections following a traditional prime-boost or prime-boost-boost regimen over the course of weeks, months, or years depending on the disease target (fig. 1A), which presents logistical and financial challenges, particularly in areas where accessing a clinic repeatedly is infeasible and mobile vaccination campaigns are common.

**Figure 1:**
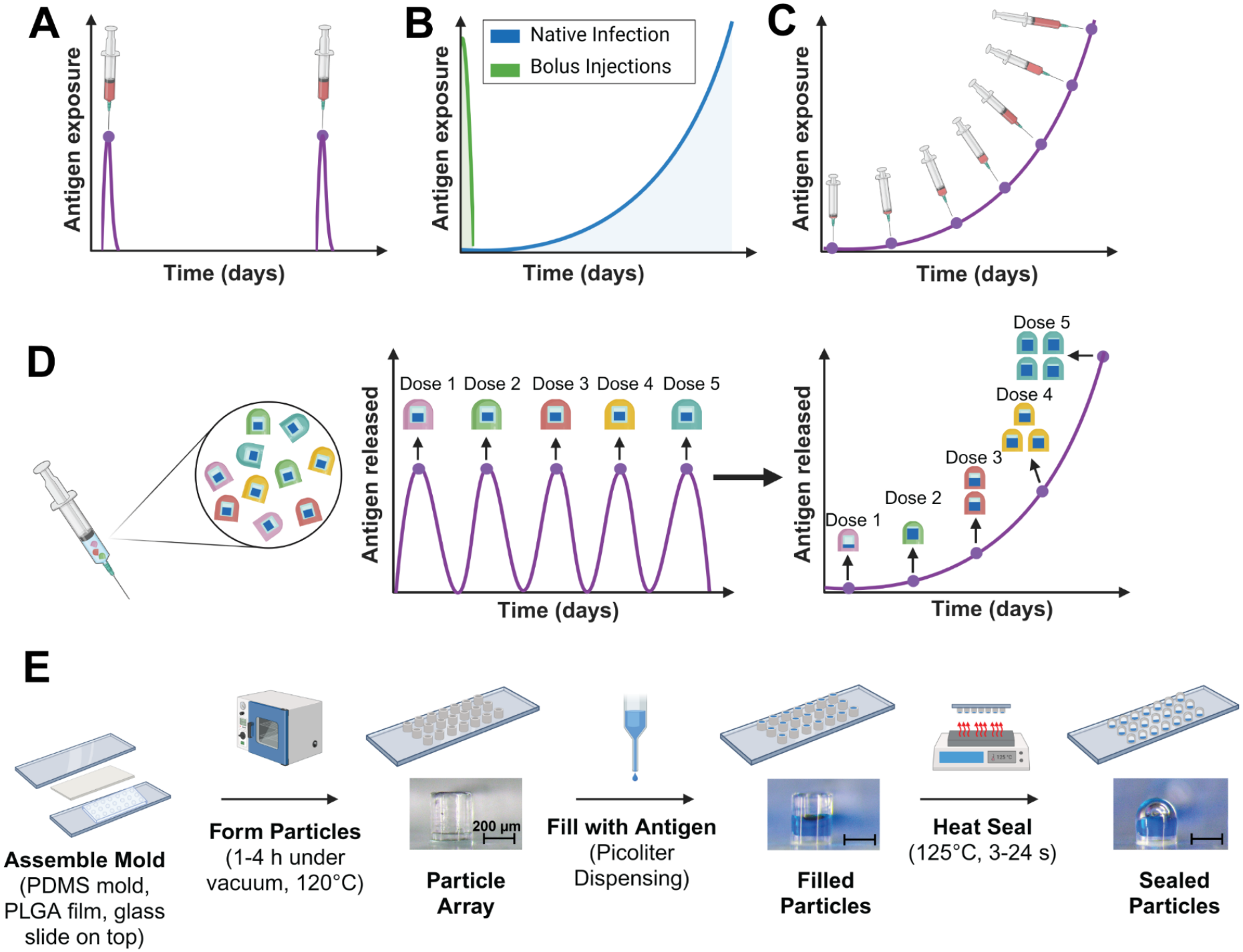
The PERK strategy mimicking the antigen kinetics of natural infections through controlled release. (A) Antigen kinetics associated with current clinical prime-boost schedules. (B) Comparison of antigen exposure profiles for bolus injections and an early-stage infection. (C) A multi-injection sequence previously used to recapitulate the antigen kinetics of natural infections. (D) Method used in this study to recapitulate the antigen kinetics of infection with a single injection. (E) Schematic showing the PULSED workflow of PLGA particle fabrication, filling, and sealing. Created in BioRender. Kunkel, A. (2027) https://BioRender.com/0vzbt2h

According to the World Health Organization (WHO), in 2021, 18.2 million eligible infants did not receive any doses of the trivalent diphtheria-tetanus-pertussis vaccine, which is considered to be among the most basic childhood vaccines. An additional 6.8 million infants were only partially vaccinated, with more than 60% of these children residing in one of ten LMICs.^5^ Unfortunately, some individuals remain at risk of infection or receive only short-lived immunity even after completing the recommended immunization schedule.^6^ It is known that infections can sometimes elicit an immune response that is both more robust and more durable than that induced by vaccine administration; however, intentional infection is not recommended as a potential immunization strategy due to the health risks.^7–9^

During an infection, cells are first exposed to a relatively small quantity of antigen corresponding to the low pathogenic burden. Then, as the pathogen replicates, the antigenic load increases, resulting in an exponentially increasing antigen exposure profile.^10–13^ In contrast, conventional vaccine formulations result in a large spike of antigen that is rapidly cleared, resulting in only transient immune exposure (fig. 1B).^14–16^ These antigen kinetics are not employed because they are immunologically optimized but rather because they have been achievable using the technology available for the past century (e.g., needles, syringes, and alum). As a result, multiple doses administered over a period of months are often required to confer sterilizing immunity at the population level. Recent studies have shown that matching the exponential antigen exposure profile of infections over a vaccination priming period, typically on the order of 2-4 weeks, can greatly enhance the immune response.^17–21^ To date, the benefit of these kinetics has been demonstrated using a sequence of repeated injections, repeated microneedle applications, or implanted osmotic pumps, which lack translational feasibility on account of their increased cost, invasiveness, and healthcare utilization (fig. 1C). Consequently, there is a need to develop a new delivery strategy that confers the immunological benefits of infection-mimicking antigen kinetics while remaining clinically feasible to implement in areas where vaccines are needed most.

The concept of potentiating a more robust immune response using controlled antigen release was first presented nearly 50 years ago,^22^ less than three years after the first demonstration of macromolecule release from a polymer.^23^ However, the benefits of controlled antigen release have been modest, likely due to kinetics that fail to recapitulate the exponentially increasing antigen exposure profile characteristic of natural infections. Instead, most controlled-release vaccine formulations exhibit a large initial burst followed by a continuous phase during which antigen is released at progressively slower rates, resulting in kinetics akin to an exponentially decreasing profile, the inverse of what is desirable.^19,24,25^ In fact, one study showed that a seven-injection sequence of exponentially decreasing antigen doses exhibited no improvement over a single injection of the same cumulative antigen dose, whereas a sequence of exponentially increasing antigen doses enhanced antibody generation nearly 50-fold.^19^

To deviate from traditional, ineffective kinetics, our lab has developed a modular delivery technology termed Particles Uniformly Liquified and Sealed to Encapsulate Drug (PULSED). PULSED microparticles loaded with antigen spontaneously release their payload in a pulsatile manner after a delay that can be tuned from days to months by changing the encapsulating material.^26^ Though PULSED is compatible with a broad array of polymers, we have prioritized the use of poly(lactic-co-glycolic acid) (PLGA) due to its long history of safe clinical use and precedence in FDA-approved controlled release systems.^27–30^ Herein, we develop, characterize, and optimize microparticles to create PULSED with Exponential Release Kinetics (PERK) formulations capable of releasing antigen in an exponential manner with only one injection (fig. 1D). We show that a single injection of PERK microparticles elicits a 1,200-fold titer improvement over a single soluble injection control, while remaining non-inferior to seven exponentially increasing soluble injections. We also observed an increase in germinal center formation, germinal center B cells, antigen-specific B cells, antigen cross-presentation, and memory cell populations in lymph nodes. Together, these results provide additional support for the benefits of infection-mimicking antigen kinetics in amplifying immunogenicity and, for the first time, demonstrate these effects in a form factor that is compatible with current clinical practices. Ultimately, PERK may have the ability to improve vaccine immunogenicity and thereby create more potent vaccine formulations or reduce the number of doses required to confer immunity to improve accessibility.

## Results

### Particle fabrication and miniaturization

To create a release system capable of recapitulating the antigen exposure kinetics of natural infections, PLGA core-shell microparticles were fabricated using the PULSED process. Briefly, we created reusable microparticle molds using computer-aided design (CAD), multi-photon 3D-printing, and soft lithography. We then pressed PLGA into the particle molds under heat and vacuum, let the polymer cool, released the particle array from the mold, filled particles with the payload of interest using a piezoelectric dispenser, inverted them over a heat source for 3-24 s to seal them, and harvested them (fig. 1E, extended data table 1). We have previously demonstrated the ability to inject PULSED microparticles subcutaneously through 18-gauge needles and achieve release after a delay of days to weeks depending on the PLGA used as the particle shell.^26^ However, vaccines are typically administered intramuscularly through 22- to 25-gauge needles to improve immunogenicity and reduce local side effects.^31–33^ Therefore, we first sought to develop a particle geometry sufficiently small to enable intramuscular vaccination using these smaller needle diameters. Therefore, we redesigned the bullet-shaped PULSED particles to have smaller external dimensions. By employing thinner walls, we were able to reduce the total volume of the particles by 67%, while reducing their core volume by just 35% (table 1).

**Table 1:** Microparticle dimensions used in the original and small microparticle CAD file.

| **Geometry** | **Height (µm)** | **Inner diameter (µm)** | **Wall thickness (µm)** | **Base thickness (µm)** | **Unsealed core volume (µm<sup>3</sup>)** |
|---|---|---|---|---|---|
| Original | 500 | 200 | 100 | 100 | 12.6x10<sup>6</sup> |
| Small | 350 | 195 | 40 | 75 | 8.2x10<sup>6</sup> |

### *In vitro* and *in vivo* release kinetics

To generate a library of PLGA particles that release their payload within a window matching the exponential injection schedule previously shown to be effective (1-12 days),^19^ acid terminated PLGA polymers with varying molecular weights and consistent 50:50 lactic to glycolic acid ratios were blended together at different ratios (fig. 3A). We determined the *in vitro* release kinetics for each composition by incubating particles filled with 500 ng of Cy5-labeled ovalbumin (OVA) and 2.5 µg of excipients (3:1 sorbitol: trisodium citrate dihydrate) in phosphate-buffered saline (PBS) at 37°C, collecting supernatant, and measuring fluorescence in those samples (fig. 3B). Both excipients used in the formulation are classified by the FDA as inactive ingredients approved for injection.^34,35^ The PLGA formulations that exhibited a delay in release (defined as the day on which the particles have released 10% of their payload) within the target timeframe were Blend 1, Blend 2, pure PLGA 2, Blend 3, and Blend 4, which released 2 ± 1, 5 ± 2, 7 ± 2, 9 ± 1, and 11 ± 1 days after incubation, respectively. PLGA 1 and PLGA 3 exhibited delays in release that were too short or too long, respectively, for our application.

**Figure 2:**
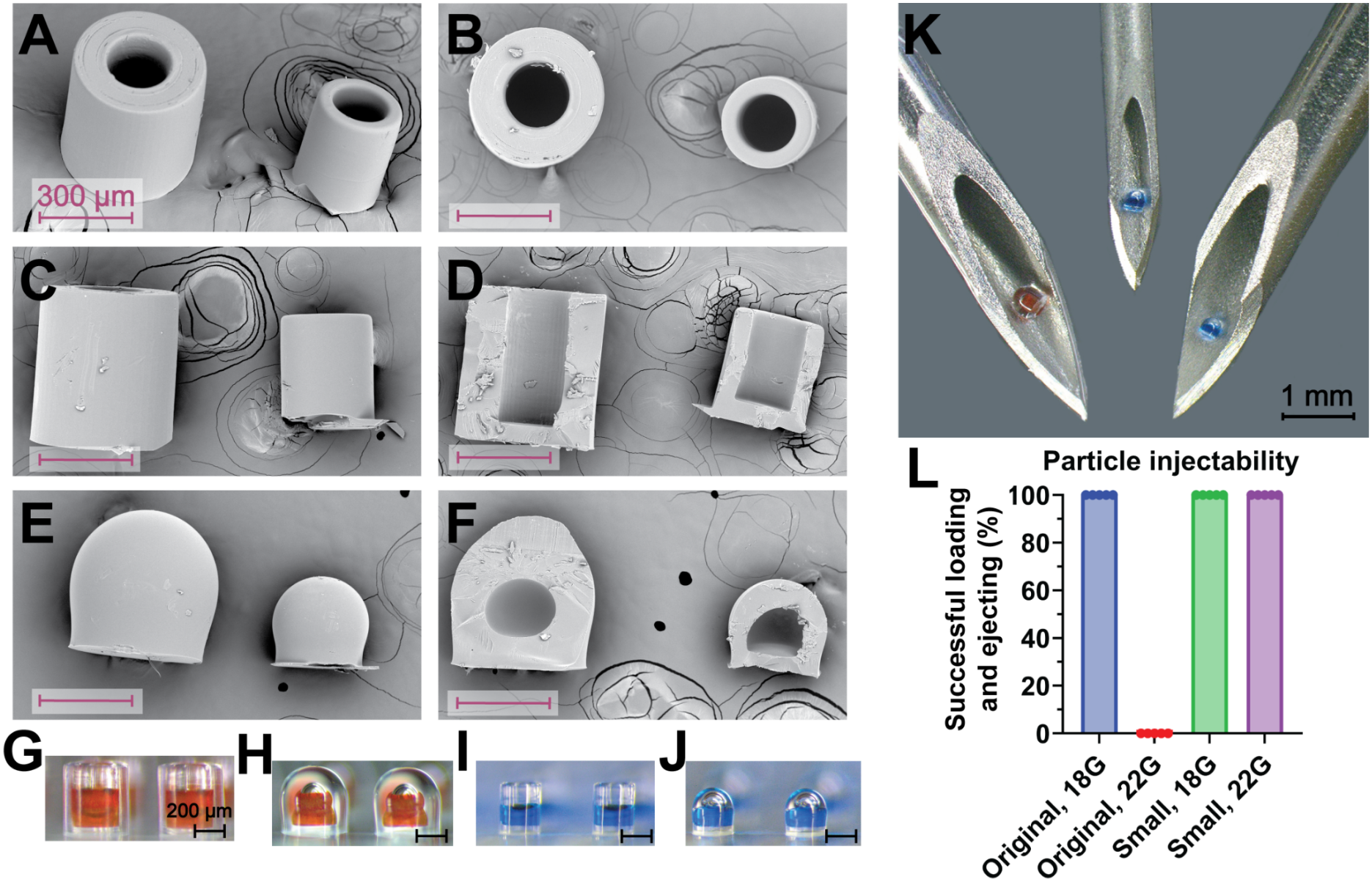
Particle miniaturization and injectability. Scanning electron microscopy images of (A) angled, (B) top, (C) side view, and (D) cross-sectional view of unsealed particles showing the original (left) and small particle (right) geometries as well as the (E) side view and (F) cross-sectional view of sealed particles. Stereomicroscopy images of particles with the original geometry (G) after filling and (H) after sealing compared to small particles (I) after filling and (J) after sealing. (K) Stereomicroscopy image of the original particle design in an 18-gauge needle (left), the new small particle geometry in a 22-gauge needle (middle), and the small geometry in an 18-gauge needle (right). Note: Images collected with different focal planes were stitched together and the background was removed in Adobe Photoshop 2026. (L) Graph comparing the reliability of microparticle loading and injection for each particle geometry and needle size studied (n=5).

**Figure 3:**
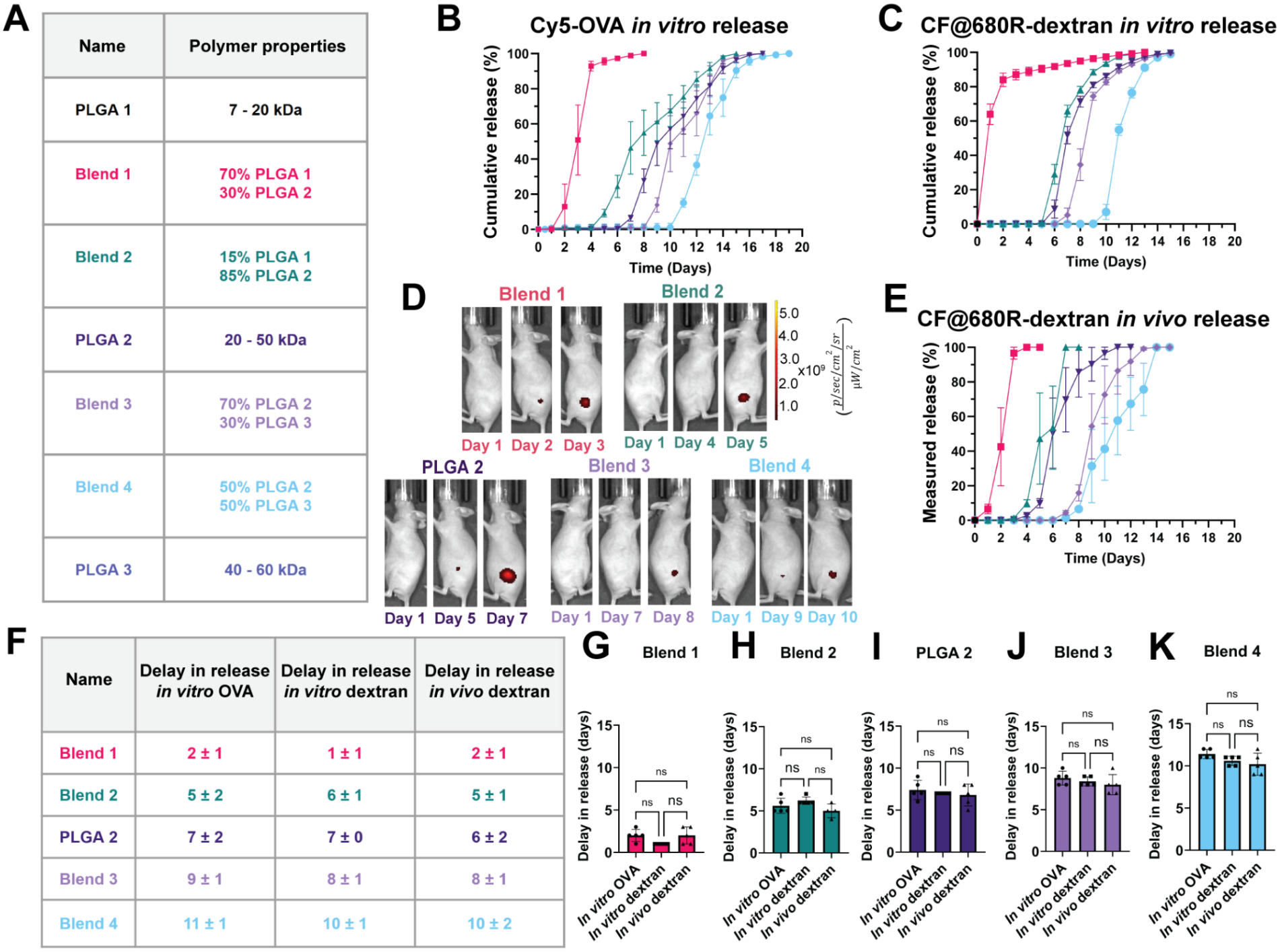
*In vitro* and *in vivo* release from particles. (A) Color-coded legend describing the properties of the polymers and polymer blends used in release studies. All PLGAs used were acid-terminated with a 50:50 lactic:glycolic acid ratio.(B) Cy5-OVA release from different PLGAs *in vitro*. (C) CF@680R dextran release from particles *in vitro*. (D) IVIS images (in radiant efficiency) of mice injected intramuscularly with CF@680R dextran-filled particles and (E) the quantified measured release from those particles *in vivo*. (F) Table outlining the delay in release *in vitro* for OVA and dextran, and *in vivo* for dextran. statistical analysis comparing the delay in release in days between the *in vivo* dextran, *in vitro* dextran, and *in vitro* OVA for (G) Blend 1, (H) Blend 2, (I) PLGA 2, (J) Blend 3, and (K) Blend 4. n=5 for all subfigures containing data. Statistical analysis was performed in GraphPad Prism 10 using a one-way ANOVA with Tukey’s correction.

We then sought to evaluate microparticle release kinetics *in vivo*. Unfortunately, it was not possible to directly image fluorescently labeled OVA release from PULSED particles since fluorescently labeled OVA is self-quenching inside particles prior to release and rapidly cleared to lymph nodes after release.^36,37^ Therefore, we evaluated *in vivo* release kinetics using an In Vivo Imaging System (IVIS) and particles containing fluorescently labeled 10 kDa dextran instead of fluorescently labeled OVA. Dextran has been used previously in this context because it is slowly cleared from the release site, providing an ample window to capture the release event with IVIS imaging.^26,38^ We first confirmed that the delay in dextran release (fig. 3C) is similar to that of OVA release *in vitro*. We then injected particles composed of the different PLGA blends intramuscularly into mice to study the *in vivo* delay associated with each PLGA formulation (figs. 3D, E). The lack of immediate release also shows that the new small particle geometry is mechanically robust enough to survive injection and residence in muscle. Dextran release timing was similar *in vitro* and *in vivo,* and OVA release *in vitro* was similar to dextran release *in vitro* (figs. 3F, G); therefore, we inferred that OVA likely releases over the same time frame as dextran *in vivo*. These results demonstrated the ability to achieve release from PULSED microparticles at time points relevant to the vaccine priming period by tuning PLGA composition, which motivated us to combine particle populations to design bespoke cumulative release kinetics with a focus on mimicking the exponential antigen release of infections.

To identify a potential formulation that would achieve exponential release over approximately 12 days by combining multiple particle types and fill levels, we first calculated the amount of OVA that would need to be loaded into each PLGA formulation to mimic kinetics previously shown to be successful with multiple injections and pumps.^19^ By titrating the amount of antigen loaded into each PLGA particle type, we obtained a combination that would theoretically lead to exponential release kinetics with an R^2^ value of 0.99 (figs. 4A, B). We then filled each PLGA formulation with the amount of Cy5-OVA identified by this projection alongside excipients to create a PULSED with Exponential Release Kinetics (PERK) formulation. One particle of each Blend 1 and Blend 2 were filled with 55 ng and 225 ng of Cy5-OVA, respectively, representing 1.1% and 4.5% of the total dose (5 µg) to be delivered, respectively. Two particles composed of PLGA 2 were loaded with a total of 900 ng of Cy5-OVA (18% of the total dose), two particles composed of Blend 3 were loaded with a total of 1,120 ng of Cy5-OVA (22.4% of the total dose), and five particles composed of Blend 4 were loaded with a total of 2,690 ng of Cy5-OVA (53.8% of the total dose), as depicted in fig. 4A. The remaining 10 ng of OVA (0.2% of the total dose) was reserved for co-administration in soluble form as the initial priming dose on day 0. Particles with different compositions were then pooled in the appropriate proportions in tubes containing PBS and incubated at 37°C to simulate *in vivo* conditions. OVA release from this PERK formulation was then evaluated by measuring the fluorescence of the supernatant collected longitudinally. Over the first 12 days of release, we measured release kinetics that can be well represented by an exponential release curve (R^2^=0.96), as shown in fig. 4C, mimicking our projection. Notably, this curve closely approximated the experimental data across the full 12 days, even at early time points (fig. 4C inset), which is immunologically important for enhancing the immune response.^17–19^

**Figure 4:**
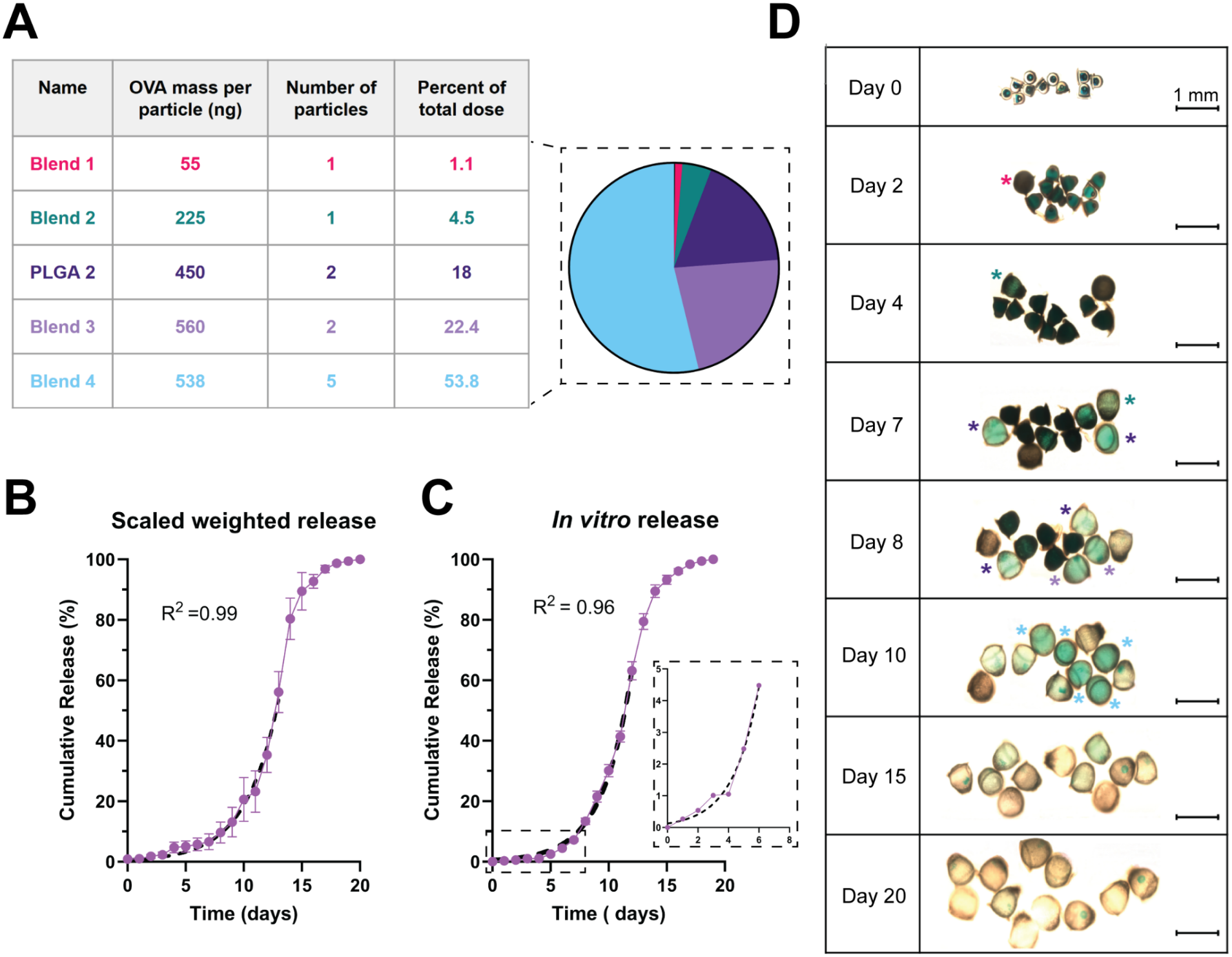
Exponential release of Cy5-OVA from pooled populations of PLGA microparticles. (A) Table detailing the PLGA compositions, the Cy5-OVA mass loaded into each particle type, the number of particles required to encapsulate that dose, and the percentage of the total dose in that particle population required in PERK. (B) Theoretical release of the PERK formulation based on the weighted aggregate of release modeled using the individual Cy5-OVA release kinetics presented in subfigure B. (C) Actual *in vitro* release kinetics of PERK. (D) Light microscopy images of the PERK formulation throughout the degradation and release process. n=5 for both graphs.

To better understand particle behavior in the PERK formulation during release, we imaged particles during incubation in PBS in parallel with supernatant collection and evaluation. After two days, one particle (see pink asterisk in fig. 4D), began to swell, presumably as water infiltrated the polymeric shell. This particle also appears to be less green in color, indicating the potential release of its fluorescent payload. Based on a matched degradation study conducted with only one particle per tube (extended data fig. 1), it is likely that this particle is composed of Blend 1, the fastest-degrading particle in the PERK formulation. This phenomenon is sequentially observed with the other particles present, with particles beginning to swell, becoming opaque, or otherwise losing coloration on day 4 (one particle, green asterisk, likely Blend 2), day 7 (two particles, purple asterisks, likely PLGA 2), day 8 (two particles, light purple asterisks, likely Blend 3), and day 10 (5 particles, blue asterisks, likely Blend 4). The transition period continues until day 20, at which point the supernatant does not exhibit fluorescence meaningfully above the background level.

### *In vivo* immune results

After confirming that PERK was capable of obtaining exponential release over the target period, we sought to evaluate the immunological consequences of this formulation. To do this, the optimized PERK formulation containing a total of 5 μg of OVA was administered in a single injection into the quadriceps of C57BL/6 mice in PBS containing 45% (w/v) polyvinylpyrrolidone as a viscosity-enhancing agent. Prior to beginning the study, all materials were endotoxin tested and found to be below 0.15 EU/mg, the upper limit recommended for preclinical research.^39^ We compared this group to mice receiving OVA across seven injections administered every other day at exponentially increasing doses (0.16%, 0.43%, 1.11%, 3.3%, 9%, 23%, and 63% of the total dose), one injection of the full 5 μg dose of OVA in soluble form, two injections of soluble OVA with 2.5 μg per injection (5 μg total) administered one month apart, or a formulation identical to the PERK formulation except for that the particles were never sealed, allowing them to release their full 5 μg dose of OVA immediately. These groups are henceforth referred to as: PERK, exponential boluses, one bolus, two boluses, and unsealed particles, respectively.

We observed that the PERK formulation elicited anti-OVA titers higher than those of all other treatments after 12 weeks, except for those induced by the series of seven exponentially increasing bolus injections (figs. 5A, B). PERK titers were approximately 3-fold higher than in the exponential boluses group; however, the difference was not statistically significant. PERK was more effective in inducing the production of OVA-specific titers than one dose-matched bolus injection (p<0.001) or two bolus injections (p<0.01) and the differences were very large. The OVA-loaded PERK formulation elicited geometric mean titers that were approximately 1,200-fold higher than those generated by a single bolus injection (fig. 5C) and approximately 50-fold higher than those produced after two bolus injections (extended data fig. 2).

**Figure 5:**
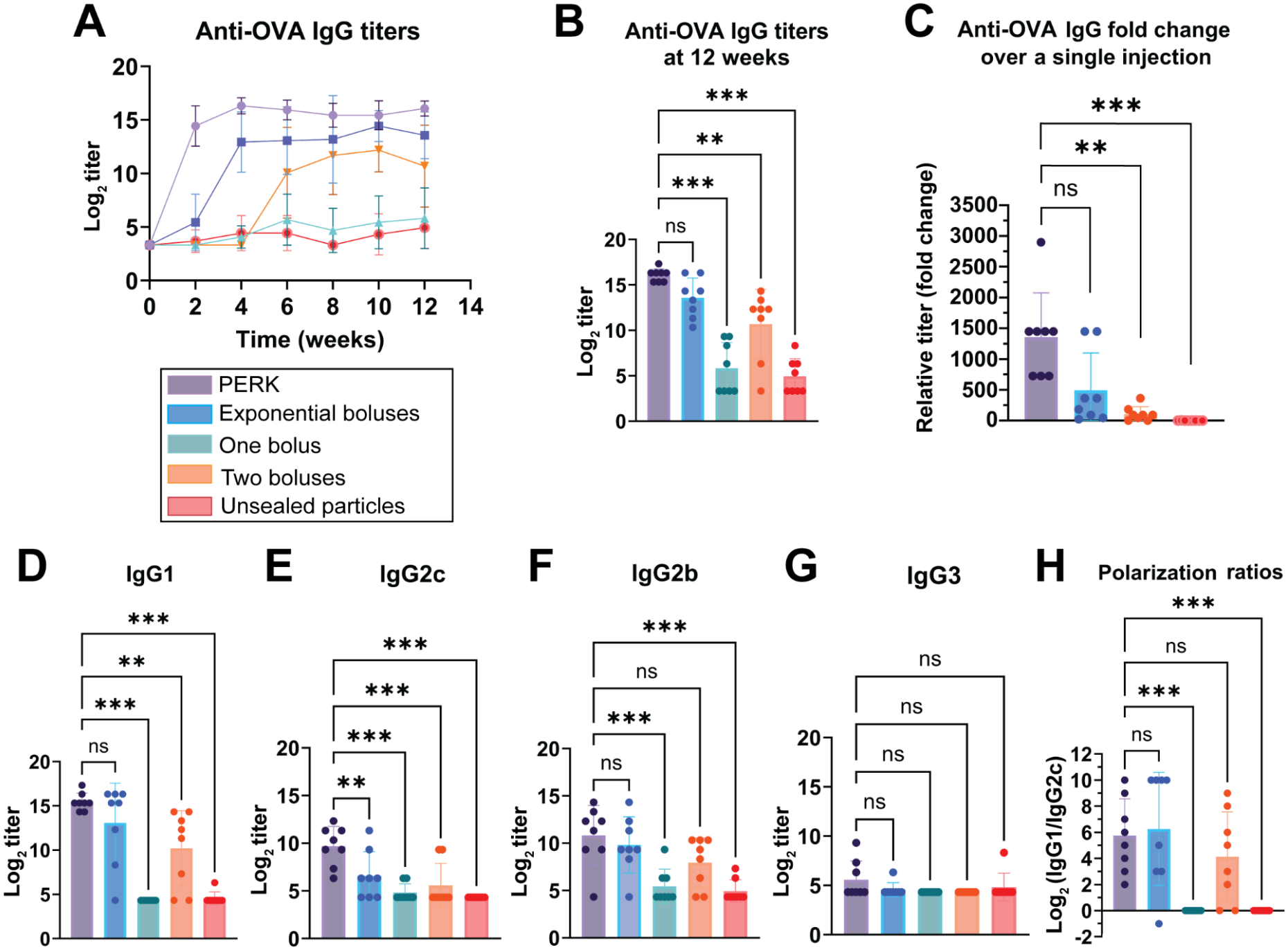
Characterization of the humoral immune response to PERK. (A) Longitudinal anti-OVA IgG titers following immunization. Note: This legend applies to all subfigures. (B) Anti-OVA IgG titers 12 weeks after initial immunization and (C) fold change of the 12-week titers over the one bolus injection of OVA control. Antibody subclasses after 12 weeks for (D) IgG1, (E) IgG2c, (F) IgG2b, and (G) IgG3 and (H) the polarization ratios (IgG1/IgG2c) showing the extent of the Th2-mediated response amongst all groups. n=8 for all subfigures. All statistical analyses were performed in GraphPad Prism 10 using a one-way ANOVA with Dunnett’s correction. *p<0.05, **p<0.01, ***p<0.001.

There was no statistically significant difference between the one bolus dose group and the unsealed particle group, suggesting that the PLGA particles themselves are not contributing meaningfully (e.g., as adjuvants) to PERK efficacy. In addition to eliciting higher titers, we also observed that antibody titers rose more quickly in response to PERK, resulting in high OVA titers just 2 weeks after administration that were far greater than those produced by any other group at that time point (p<0.001). Exponential boluses did not significantly increase OVA-specific antibody titers at 2 weeks after the initiation of OVA dosing compared to background levels, but showed a rapid increase in titers between 2 and 4 weeks after initial administration (p<0.001). Finally, the two boluses group showed its largest geometric increase in titers at week 6, following the second bolus OVA injection administered on week 4, as expected.

We next evaluated the presence of different antibody subclasses. We observed significant increases in IgG1, IgG2c, and IgG2b levels as well as the IgG1/IgG2c polarization ratio (p<0.001) in mice treated with PERK compared to either of the other two single-injection groups (i.e., one bolus and unsealed particles), as shown in figs. 5D-H. The IgG1 and IgG2c levels induced by PERK were also superior to those evoked by two bolus injections (p<0.01 and p<0.001, respectively). The titers achieved by PERK were not statistically significantly different from those induced by the series of seven escalating bolus injections for any subclass studied, with the exception of IgG2c, for which PERK titers were higher. Since C57BL/6 mice do not express IgG2a,^40^ IgG2c provides the best metric by which to evaluate the Th1 response, and the data suggest that PERK elicits the strongest Th1 response of the groups we tested. Nevertheless, we observed that, like the exponential boluses and two boluses, PERK showed a Th2-skewed response based on the IgG1/IgG2c polarization ratio (fig. 5E)^41,42^, with a significantly stronger Th2-prone response from the PERK group relative to the single bolus control and unsealed particle group (p<0.001). As expected for IgG3 with a T-cell-dependent antigen like OVA, we see very few data points above the limit of detection of the assay and no statistically significant differences between groups.^43,44^

To further understand the immune response to the PERK microparticle formulation, we conducted flow cytometry to evaluate the cell populations present in inguinal lymph nodes harvested from four representative mice 14 weeks after their first injection, following the administration of a soluble challenge dose one week prior to tissue collection (extended data table 2).

We found that relative to mice receiving one bolus or unsealed particles, the PERK system elicited significantly higher levels of CD95+ GL7+ B cells, pointing to a higher level of germinal center production (fig. 6A).^19,45^ We also observed an increased prevalence of H-2k^b^ bound to SIINFEKL in CD11c+ cells (fig. 6B), indicating higher antigen cross-presentation on MHC Class I molecules in mice that received PERK.^46,47^ We did not see significant differences in T follicular helper (Tfh) cells, defined as CD4+ T cells that are CXCR5+ and PD-1+,^17^ as shown in fig. 6C.

**Figure 6:**
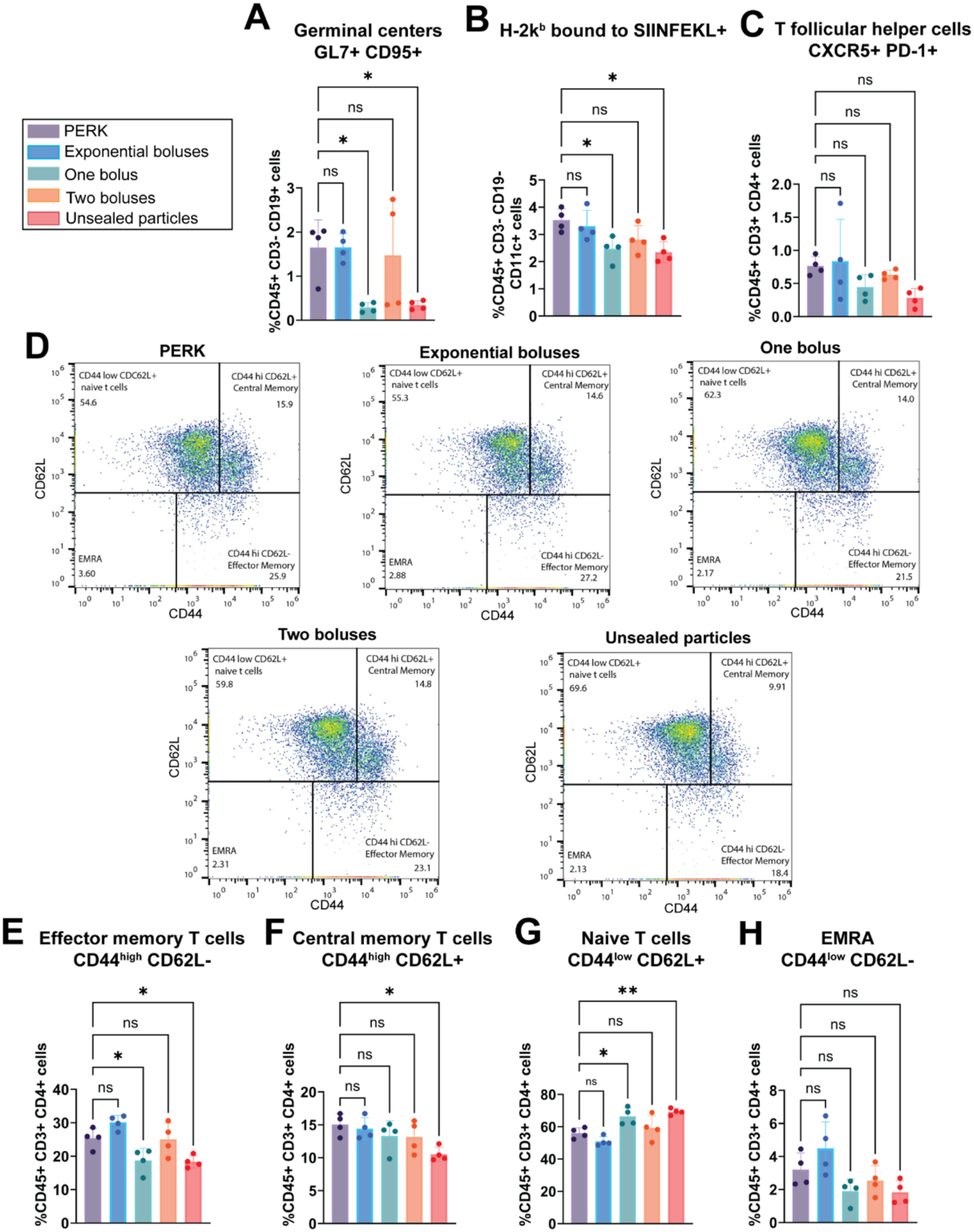
Analysis of immune cell populations in inguinal lymph nodes following OVA immunization. (A) Percent of CD45+ CD3- CD19+ cells that were also GL7+ and CD95+, demonstrating the presence of germinal centers within the B cell population. (B) Percent of CD45+ CD3- CD19- CD11c+ cells that were presenting the MHC class I OVA tetramer SIINFEKL, reflecting an OVA-specific immune response. (C) Percent of CD45+ CD3+ CD4+ cells that were also CXCR5+ and PD-1+, classified as T follicular helper cells. (D) Flow cytometry plots of a representative mouse from each group, gated for CD45+ CD3+ CD4+ cells that are then gated using CD44 and CD62L to be classified as either naive T cells, central memory T cells, effector memory T cells, or terminally differentiated effector memory cells re-expressing CD45RA (EMRA) cells. (E) Effector memory, (F) central memory, (G) naive, and (H) EMRA T cell populations quantified for all mice within each group. All statistical analyses were performed in GraphPad Prism 10 using a one-way ANOVA with Dunnett’s correction. *p<0.05, **p<0.01 (n=4 for all subfigures).

Additionally, we observed differences in the populations of memory cells that were evaluated, which were gated using CD44 high and low, and CD62L + or - (fig. 6D).^48–51^ The PERK group showed significant increases in central memory T cells (T_CM_), which reside in secondary lymphoid organs and rapidly proliferate and differentiate into activated effector memory cells,^52–54^ and effector memory T cells (T_EM_), which circulate through the blood and peripheral tissues and readily secrete cytokines when re-stimulated or re-infected.^53,55,56^ PERK also significantly reduced the presence of naive T cells, which circulate through secondary lymphoid organs such as lymph nodes and the spleen awaiting initial antigen encounter and activation (figs. 6E-G).^57,58^ We did not see statistically significant differences in terminally differentiated effector memory T cells re-expressing CD45Ra (EMRA),^59,60^ which lack the ability to proliferate but exhibit rapid and strong cytotoxic function (fig. 6H).

To gain an understanding of how PERK impacts cell response with spatial resolution, iliac lymph nodes were harvested, sectioned, and stained (extended data table 3, extended data figs. 3,4).

For the PERK group, we observed well-defined germinal center formation within the B cell follicles, as well as GL7+ cells within the extra-follicular region of the lymph node (fig. 7A). Mice receiving one bolus injection formed significantly fewer germinal centers than mice receiving PERK (fig. 7B, C). Though there was no significant difference in germinal center size, (fig. 7D), there was a significant increase in the number of germinal centers formed within the lymph nodes of the PERK mice relative to mice receiving either one bolus or unsealed particles (fig. 7C). There was a significant increase in total GL7+ area, as well as GL7+ area in B cell regions, and GL7+ cells in the extra-follicular regions for the PERK mice relative to one bolus, two boluses, and unsealed particle groups, while remaining non-inferior to the exponential boluses mice (fig. 7E-G). Additionally, there was a similar pattern of localization of Ki-67+ B cells within the B cell zones in dense clusters, providing additional evidence supporting the formation of germinal centers in the PERK group (fig. 7H).^61–63^ Cells expressing anti-OVA antibodies were also identifiable in PERK mice.^64–66^ In contrast, both Ki-67 and anti-OVA antibodies were largely absent in lymph nodes from mice that received one bolus injection (fig. 7I). Quantitatively, there was a significant increase in Ki-67+ cells within the B cell regions as well as cells expressing anti-OVA antibodies within extra-follicular regions for the PERK group relative to all other groups, including the exponential boluses group (figs. 7J-K).

**Figure 7:**
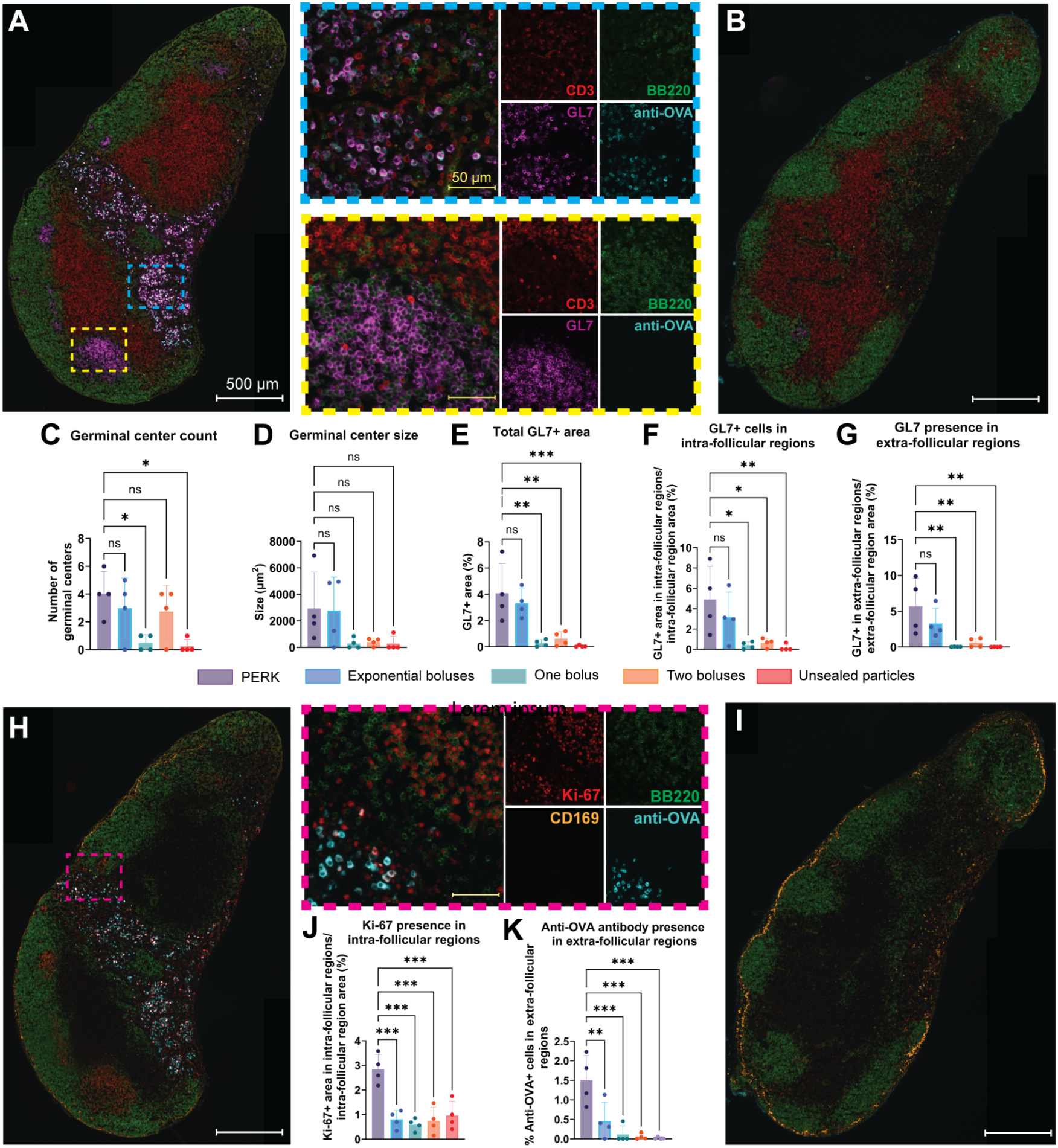
Immunofluorescence staining of iliac lymph nodes harvested from mice following OVA administration. (A) Representative lymph node section from the PERK group stained for CD3 (red), BB220 (green), GL7 (pink) and anti-OVA antibodies (cyan). The blue dashed box shows co-localization of cells in the extra-follicular region. The yellow dashed box shows the formation of a germinal center within the B cell follicle. (B) Representative lymph node section from the one bolus group with the same stains described in subfigure A. (C) Quantification of germinal centers production. (D) Quantification of germinal center size. (E) Total GL7+ area relative to total lymph node area. (F) Quantification of GL7+ area within intra-follicular regions relative to the total area of intra-follicular regions. (G) Quantification of GL7+ area within the extra-follicular region relative to the total extra-follicular region area. (H) Representative lymph node section from PERK mice stained for Ki-67 (red), BB220 (green), CD169 (orange), and anti-OVA antibodies (cyan). The pink dashed box shows the boundary between a B cell follicle and the paracortex. (I) Representative lymph node section from the one bolus group with the same stains described in subfigure H. (J) Quantification of Ki-67 area within intra-follicular regions relative to the total area of intra-follicular regions. (K) Quantification of Ki-67 area within the extra-follicular regions relative to the total area of the extra-follicular regions. All statistical analyses were performed in GraphPad Prism 10 using a one-way ANOVA with Dunnett’s correction. *p<0.05, **p<0.01, ***p<0.001 (n=4 for all subfigures).

## Discussion

In this work, we introduce the PERK platform, which amplifies the adaptive immune response by mimicking the exponential antigen kinetics of natural infections to achieve a highly robust adaptive immune response after just a single injection. Further, by miniaturizing our existing PULSED particles, we enabled particle passage through needles relevant for both pediatric vaccination and intramuscular vaccination in mice. Therefore, unlike past studies showing the beneficial impact of exponential release using methods that are not likely to be clinically feasible (e.g., surgical implantation, many closely spaced injections), PERK can be implemented without deviating from the current standard-of-care procedures for vaccination.

The PERK formulation of OVA outperformed both a single soluble injection and the single injection of unsealed particles in nearly every immunological metric evaluated, underscoring the immunological value of this platform. With respect to humoral immunity, PERK elicited OVA-specific antibody titers that were approximately 1,200-fold higher than those elicited by one bolus injection. Flow cytometry revealed that there was a significant increase in germinal center production in the inguinal lymph node for the PERK group relative to either of these groups, which is a hallmark of vaccine efficacy, as they lead to rapid future responses, durable protection, and affinity maturation.^67–69^ Additionally, the PERK mice had an increased prevalence of H-2k^b^ bound to SIINFEKL in dendritic cells relative to either of these single-injection treatments, which likely indicates a higher level of antigen cross-presentation on MHC Class I molecules in the mice who received the exponential particles.^46,47^ There was no statistical difference in T follicular helper cell presence or the presence of EMRA cells, unlike the other memory cell counterparts. However, the differences in T_EM_ cells and T_CM_ cells between groups indicate a significantly more robust, durable, and effective adaptive immune response in the PERK group^57,70,71^ relative to the single bolus and unsealed particles groups due to the ability of T_CM_ cells to rapidly expand when re-encountering an antigen and T_EM_ cells’ function of migrating and immediately producing cytokines.^70,72,73^ Lymph node staining further demonstrated the differences in germinal center production between groups,^74–76^ as well as differences in the presence of Ki-67+ cells in intra-follicular regions,^61–63^ and cells expressing anti-OVA antibodies.^64–66^ It was found that, with the context of spatial resolution, relative to the negative control groups, the PERK group showed a significant increase in dense, germinal center cluster formation within intra-follicular zones, as well as GL7+ migrating cells in the extra-follicular zones, likely memory B cells or plasma cells, which help provide durable and long-term immunity,^77^ since they also largely express anti-OVA antibodies.^78–80^ Additionally, because the improved response was not observed in mice receiving unsealed particles consisting of the same antigen, polymers, and excipients, this benefit can be primarily attributed specifically to the antigen release kinetics rather than microparticle adjuvancy. Improving the immunogenicity of vaccines by replacing traditional vaccine formulations with a PERK formulation could confer clinical advantages, including the ability to increase seroconversion rates and the duration of protective immunity provided by sub-optimal antigens or even increase cross-protection by elevating low-abundance, cross-reactive antibodies above the threshold required for protection.

PERK also significantly enhanced the immune response compared to two bolus injections by many metrics studied, though there was no statistically significant difference between the groups in several metrics. Nevertheless, there were no metrics by which two bolus injections outperformed one PERK injection. PERK elicited an approximately 50-fold higher OVA-specific antibody titer response. Additionally, compared to the two boluses group, PERK induced the formation of larger germinal centers, an increased presence of extra-follicular GL7+ cells, which are likely memory B cells or plasma cells, and an increased presence of anti-OVA antibodies in iliac lymph nodes. Taken together, these results suggest that PERK may have the potential to elicit a similar or potentially superior immune response while reducing the number of antigen injections required. If proven, this property could have major implications for improving global vaccination rates by reducing the logistical burdens to vaccine access in low-resource settings. PERK was developed to mimic the antigen kinetics of seven bolus injections and, consequently, initiate the same antigen-specific adaptive immune responses. For a majority of metrics, this expectation was realized; however, there were some metrics by which PERK outperformed the exponential boluses, notably in the speed of the adaptive immune response (2 weeks versus 4 weeks), the level of IgG2c titers achieved, and anti-OVA antibody presence in iliac lymph nodes. Therefore, it may be a benefit to the smoother exponential antigen kinetics achieved by PERK, or the PLGA particles may have some small beneficial effect. An accelerated onset of protection is also highly desirable for clinical vaccination, especially during an outbreak. This benefit is also in addition to the benefit of reducing the dosing schedule from multiple injections down to a single injection.

Overall, we observed a largely Th2-mediated response for the PERK, exponential boluses, and two boluses groups, and a balanced response for the one bolus and unsealed particle groups, classified by the antibody subclassing results. The increased prevalence of the IgG1 subclass, which is considered anti-inflammatory with strong binding to Fc*γ*RIII and Fc*γ*RIIb, points to a strong Th2 response and humoral regulation.^81,82^ The IgG2c and 2b subclasses, which are considered pro-inflammatory and mediates complement-fixing and binds to Fc*γ*RI, Fc*γ*RIV, and all activating Fc*γ*Rs,^82–84^ was also stronger for the PERK mice. IgG3 and IgG2b subclasses dominate early in mice, when T cell help is limited, with IgG2c increasing in response as helper T cell function increases.^81^ This could explain the lower expression of IgG2b, since it is largely responsible for Fc*γ*R-mediated effectors in early response.^81,82^ The lack of IgG3 presence in this case is expected, as an unadjuvanted OVA vaccine requires activation from T cells before B cell activation.^85–88^

In summary, PERK is well positioned as a strategy that leverages antigen kinetics-driven immune amplification in a dosing format that is well aligned with current clinical immunization practices. Consequently, it represents an attractive tool for addressing real-world deficiencies in vaccination, with possible implications for accelerating the onset of immunity, increasing seroconversion rates, enhancing cross-reactivity, prolonging the duration of immunity, or reducing the number of doses needed to confer immunity. However, additional studies using clinically approved vaccine antigens are needed to evaluate PERK’s long-term clinical potential.

## Materials and methods

### Mold generation

Particle geometries were generated using SolidWorks 2022 (Dassault Systèmes, Waltham, MA) and saved as an STL file to be later converted into a file compatible with the Nanoscribe Photonic Professional GT laser lithography system (Nanoscribe GmbH, Karlsruhe, Germany) using Describe. Microparticle arrays were printed using a 10x objective and IP-Q photoresist onto a silicone wafer that was previously plasma-treated with oxygen and incubated overnight in a solution containing 1% 3-(trimethyoxysilyl)propyl methacrylate in ethanol.

Inverse molds were then fabricated by coating the nanoscribed array with 60 µL of trichloro(1H,1H,2H,2H,-perfluorooctly)silane (Sigma-Aldrich, St. Louis, MO) via passive vapor deposition in a desiccator under house vacuum for 1 h. Sylgard 184 PDMS (Dow Chemical Company, Midland, MI) was mixed thoroughly at a 9:1 base polymer: curing agent ratio, before being centrifuged for 3 min at 300 rcf, and poured onto the arrays. The mixture was then placed in a vacuum chamber for 2 h to ensure all bubbles had cleared. Polytetrafluoroethylene (PTFE) spacers 800 µm in thickness were then placed at the edges of the arrays, and a glass microscope slide cleaned with acetone was placed on top of the spacers, creating a sandwich that was clamped on all sides with clips. The sandwiches were placed in an oven to cure at 120°C without vacuum for 16-20 h and then allowed to cool to room temperature before separating.

In order to scale up the number of molds and therefore PLGA arrays, Norland Optical Adhesive (NOA) 86H (Norland Products, Cranbury, NJ) positive arrays were generated by first treating the PDMS molds with trichloro(1H,1H,2H,2H,-perfluorooctly)silane as described above, before submerging them in uncured NOA 86H and allowed to degas under vacuum, protected from light until the bubbles had cleared. A glass microscope slide cleaned with acetone was placed directly on top of the PDMS mold, with an additional glass slide with adhesive PTFE placed on each side of the sandwich to aid in separation and enhance structural integrity. The sandwich was compressed, placed in the oven to cure at 120°C overnight (16-20) h, and allowed to cool to room temperature before being disassembled. Molds were then cured in a UV oven for 2 h before use to complete crosslinking. NOA 86H molds were then used to fabricate additional PDMS molds following the same process described above.

### Polymer blending, film production, and particle preparation

PLGA polymers of varying molecular weights (Evonik Corporation, Piscataway, NJ) were combined in plastic scintillation vials (Thermo Fisher Scientific, Waltham, MA) at differing ratios with a final mass of approximately 1 g. Next, 2 mL of dichloromethane was added to each vial, and the mixture was stirred until homogeneous. The solvent was then evaporated using a Genevac EZ-2.4 ELITE Evaporator System (SP Industries, Gardiner, NY) at 60°C for at least 4 h, or until all solvent had evaporated. PLGA blends were then removed from their vials and stored in a desiccator at room temperature until use. The PLGAs used for these studies were termed PLGA 1 (7-20 kDa), PLGA 2 (20-60 kDa), and PLGA 3 (40-80 kDa). All PLGAs had a constant lactic: glycolic acid ratio of 50:50 and were carboxylic acid-terminated. The manufacturer provided all molecular weight values. Blend 1 was comprised of 70% PLGA 1 and 30% PLGA 2, Blend 2 was 15% PLGA 1 and 85% PLGA 2, Blend 3 contained 70% PLGA 2 and 30% PLGA 3, and Blend 4 was 50% PLGA 2 and 50% PLGA 3.

Blends were pressed into films at a ratio of 2 mg per 1 µm of desired film thickness. Desired film thickness was calculated based on the geometry of the particle and the number of particles per array. Blends were then placed between two fluorinated ethylene propylene sheets (Fluorolab, Biver, NH) inside a polyester shim (McMaster Carr, Elmhurst, IL) and pressed using a C-clamp at 120°C under vacuum. The films were allowed to heat for a total of 1 h, tightened after 30 min, and then tightened again 15 min later. Films were allowed to cool and then stored in a desiccator at room temperature until use.

Microparticle arrays were fabricated by first treatingthe PDMS molds with trichloro(1H,1H,2H,2H,-perfluorooctly)silane using the same process described previously. PLGA films were then placed on top of the PDMS mold, ensuring that all features were covered. A glass slide that had been cleaned with acetone was then placed on top of the film and held in place using a clamp. The sandwich was then heated at 120°C for 1 h under vacuum. The sandwich was then cooled to room temperature before removing the mold to reveal particles attached to the slide. Slides containing particles were then stored at room temperature in a desiccator until use.

### Antigen labeling and purification

OVA was labeled with 3 M equivalents of Cy5-NHS ester (Vector Laboratories, Scottsdale, AZ) in 0.5 M sodium bicarbonate buffer at pH 9.6 overnight at room temperature, protected from light. Labeled OVA was then purified using size exclusion chromatography to remove endotoxin and unreacted dye using a HiLoad Superdex 200 pg preparative size exclusion column (Cytiva, Marlborough, MA).

### Endotoxin testing

All materials used for *in vivo* immune studies were tested for endotoxin using the HEK-Blue mTLR4 reporter cell line (InvivoGen, San Diego, CA). PLGA particles were placed in endotoxin-free water and allowed to degrade at 37°C for one week prior to testing. Excipients and OVA were dissolved in endotoxin-free water immediately before testing. Samples and an endotoxin bacterial lipopolysaccharide standard curve ranging from 0.075 to 5 endotoxin units (EU) per mL were plated 20 µL per well on a tissue culture-treated flat bottom 96-well plate (VWR, Randor, PA), followed by 180 µL of cells seeded at 100,000 cells/well in growth media (DMEM containing 10% v/v fetal bovine serum, 100 U/mL penicillin, 100 µg/mL streptomycin, 1x HEK-Blue Selection Media, and 0.2% v/v Normocin). The plate was then incubated at 37°C and 5% CO_2_ for 22 h before adding 20 µL of cell supernatant to 180 µL QuantiBlue detection buffer (InvivoGen, San Diego, CA), which was subsequently incubated at 37°C and 5% CO_2_ for 75 min. The absorbance was then measured using a microplate reader (Tecan U.S. Inc., Morrisville, NC) at 630 nm, and endotoxin content was quantified using a standard curve.

### Particle filling

Microparticle arrays were filled with antigen using a SciFLEXARRAYER S3 picoliter dispensing apparatus (SCIENION, Phoenix, AZ). Microparticles containing dextran were filled using a SCIENION PDC-70 tip with type 3 coating, and particles filled with OVA were filled using a SCIENION PDC-70 tip with type 4 coating. All materials were dissolved in endotoxin-free water and sterile-filtered through a 0.2 µm PES membrane filter (Corning Inc., Corning, NY. The drop size, drops per cycle, and number of dispensing cycles were changed to reach the desired amount of material per particle. Filling accuracy was assessed and determined using fluorescently labeled materials.

Particles containing Cy5-labeled ovalbumin used for *in vitro* release studies were filled with 500 ng of OVA and 2.5 µg of excipients using a single solution containing 25 mg/mL ovalbumin, 75 mg/mL of sorbitol, and 25 mg/mL trisodium citrate dihydrate (Thermo Fisher Scientific). Particles containing CF@680R dextran (Biotium Inc., Fremont, CA) used for *in vivo* imaging studies were first filled with 0.5 µg using a 30 mg/mL solution, followed by a solution containing 75 mg/mL of sorbitol and 25 mg/mL trisodium citrate dihydrate until 2 µg of excipient had been filled. Particles containing Cy5-labeled OVA for *in vivo* immune studies were filled with a single solution containing OVA and excipient until the desired amount of OVA was reached for the respective PLGA formulation. All particles were then filled with a solution containing only excipient until a final mass of 3 µg was reached.

### Particle sealing and harvesting

Particles were sealed by inverting the slide-adherent microparticle arrays and positioning them 400 µm above a hot plate set at 125°C. The particles were allowed to heat for a duration sufficient to seal the particles, which depended on the PLGA used, though sealing times generally ranged from 3 to 24 s. Following sealing, particles were then harvested using a scalpel and stored at 4°C with desiccant prior to use.

### *In vitro* release kinetics

Following harvesting, particles were submerged in 150 µL PBS (pH 7.4) and placed on an orbital shaker at 37°C. Once a day, particles were removed and vortexed for 2 s at 3,000 rpm before centrifuging on the pulse setting for 2 s to collect any condensation to the bottom of the tube. All 150 µL was then collected and replaced, and the samples were run on a microplate reader (Tecan U.S. Inc.) against a standard curve to measure fluorescence. Particles were also imaged each day using an EVOS M5000 (Thermo Fisher Scientific) in the red, green, blue light channel and Cy5 channel in order to further track degradation and release over time. Images were stitched together, and background color was removed in Adobe Photoshop 2026.

### *In vivo* administration

All animal studies were conducted in accordance with IACUC-approved protocol 25-205 at Rice University in Houston, TX. All mice were purchased at the youngest available age while weighing 19-20 grams (12 - 14 weeks old) from Charles River Laboratories (Wilmington, MA). For imaging studies, female SKH1-Elite or C57Bl/6 mice were anesthetized using a continuous flow of 2.5% isoflurane and placed onto a heating mat for injection. Mice were then injected intramuscularly into the left quadricep with particles containing fluorescently labeled dextran in 50 µL of 45% polyvinylpyrrolidone (Hampton Research, Aliso Viejo, CA, MW ∼10,000 kDa) in 1xPBS using a 22 gauge thin walled needle (Thermo Fisher Scientific). For immune response studies, female C57BL/6 mice were injected intramuscularly in the left quadricep with particles or controls containing fluorescently labeled ovalbumin in the same manner as dextran particles.

### *In vivo* imaging studies

SKH1-Elite mice (n=5 per group) were imaged using a PerkinElmer In Vivo Imaging System (IVIS) following particle injection as described above. Animals were anesthetized with continuous flow of 2.5% isoflurane and placed on the heated stage on their side in the same orientation each day. Images were collected daily and spectrally unmixed in order to remove tissue autofluorescence. Radiant efficiency was calculated by positioning equally-sized regions of interest over the particle fluorescent signal.

### Serum collection and antibody titer measurement

The C57BL/6 mice (n=8) used for immune response studies were bled via submandibular vein puncture prior to injection, and then 2, 4, 6, 8, 10, and 12 weeks following injection. Blood samples were centrifuged at 4°C for 20 min at 3,000 rcf to separate out the serum which was then collected and stored at -20°C until use. Maxisorp plates (Thermo Fisher Scientific) were coated with 100 µL 1 µg/mL ovalbumin in 0.1 M pH 9.6 carbonate-bicarbonate buffer and incubated at 4°C on an orbital shaker overnight. Plates were washed with 0.5% tween-20 in 1xPBS (PBST) with 300 µL 3 times. Plates were blocked using a 5% Blotto Immunoanalytical Grade Non-Fat Dry Milk (Blotto) (Rockland Immunochemicals, Limerick, PA) solution in PBST (PBSTM) for 2 hs at room temperature. During the blocking step, serum was diluted in non-adhering plates in PBSTM beginning with a 20-fold dilution, followed by 2-fold dilutions across the plate. Maxisorp plates were then washed 3 times with PBST, and 50 µL of the diluted serum samples were transferred to the plates and allowed to incubate for 2 h at room temperature. The plates were washed with PBST 3 times and 100 µL of horseradish peroxidase (HRP)-conjugated rabbit anti-mouse IgG (Jackson ImmunoResearch, West Grove, PA) diluted 1:1,000 in PBST was added to the wells and allowed to incubate for 2 h at room temperature. Plates were then washed 5 times with PBST and wells were developed using 100 µL SureBlue TMB solution (SeraCare, Milford, MA). The reaction was stopped after 2.5 min by adding 100 µL of 1N sulfuric acid solution, and absorbance was read at 450nm with a reference measurement at 650nm on Tecan plate readers (Tecan Group U.S.).

For antibody subclasses, the same procedure was followed, but the secondary antibody used was either specific for IgG1, IgG2c, IgG2b, or IgG3 (Jackson ImmunoResearch, West Grove, PA), and were diluted 1:1,000 in 5% Blotto solution. Plates were washed and developed following the same method described above, and allowed to develop for 2.5 min before the reaction was stopped and the plates were read. Antibody subclasses were run only on the 12-week serum samples.

Antibody titers were reported as the last dilution at which sample absorbance was at least 2-fold greater than that of naïve serum for each mouse, where there were at least 2 subsequent wells with lower than 2 times the background signal and the signal remained above the mean of the 1:40,960 dilutions across all plates read on that plate reader, plus 2 times the standard deviation.

### Flow cytometry

Mice were euthanized, and inguinal lymph nodes were harvested 7 days following challenge injection of OVA. Lymph nodes were processed by first incubating in a 0.5 mL solution of Dulbecco’s Modified Eagle Medium (DMEM) (Thermo Fisher Scientific) with 1mg/mL collagenase IV (Sigma-Aldrich, Burlington, MA) and 40 µg/mL DNase I (Sigma-Aldrich, Burlington, MA) for 30 min at 37°C on an orbital shaker. The solution was then spun down for 5 min at 250 rcf. The supernatant was removed, and the lymph nodes were submerged in 0.5 mL of a DMEM solution containing 2 mg/mL collagenase D (Sigma-Aldrich, Burlington, MA) and 40 µg/mL DNase I and incubated for 15 min at 37°C on an orbital shaker. Lymph nodes were then pipetted up and down vigorously until the solution was homogeneous before adding 0.5 mL 10 mM ethylenediaminetetraacetic acid (EDTA) to stop the reaction. The solution was then pipetted again approximately 50 more times to ensure the solution was homogeneous and then passed through a 70 µm cell strainer, followed by a 35 µm cell strainer. The solution was then centrifuged at 250 rcf at 4°C for 5 min. The supernatant was removed and cells were counted and resuspended at their appropriate dilutions.

One million cells were resuspended in a buffer solution containing 28 µL eBioscience Flow Cytometry Staining Buffer (Thermo Fisher Scientific), 2 µL Fc block (Biolegend, San Diego, CA), and 10 µL Brilliant Stain Buffer (Becton, Dickinson and Company, Franklin Lakes, NJ). Samples containing the SIINFEKL tetramer antibody were added at this step, and all samples were allowed to incubate for 45 min on ice. Next, antibody cocktails (Biolegend, San Diego, CA, and Becton, Dickinson and Company, Franklin Lakes, NJ) were added at their appropriate concentrations, and cells were allowed to incubate on ice for 30 min. 1 mL of cold 1xPBS was then added to each tube, and samples were then centrifuged at 200 rcf for 7 min at 4°C. Supernatant was then removed and cells were then resuspended with 1mL of 1xPBS with 1µL of live/dead stain (Thermo Fisher Scientific) and allowed to incubate on ice for 30 min. Cells were then centrifuged at 200 rcf at 4°C for 7 min. Supernatant was removed, cells were resuspended in 200 µL of flow buffer, and filtered into sterile single cell flow strainer tubes (Thermo Fisher Scientific) and read on an SA3800 flow cytometer. Results were analyzed using FlowJo software.

### Lymph node immunofluorescence staining

Iliac lymph nodes were harvested and fixed in formalin (Thermo Fisher Scientific) at 4°C overnight before transferring to a 15% sucrose solution until tissue sank to the bottom of the tube, followed by a 30% sucrose solution overnight at 4°C. Organs were then frozen down in Optimal Cutting Temperature medium (OCT) (Thermo Fisher Scientific) and sectioned into 5 µm sections using a cryostat (Leica Biosystems, Deer Park, IL), and stored at -80°C until use. When staining for cell surface markers, lymph nodes were washed with 1xPBS and then blocked with SuperBlock solution (Thermo Fisher Scientific) for 30 min. Sections were then allowed to incubate with stains overnight at 4°C before washing with 1xPBS, mounting, and imaging using an EVOS M5000. Images were stitched together and analyzed in Fiji ImageJ.^89^ A full list of antibodies and stains used can be found in the supplemental information.

### Statistics

Statistical analyses were performed in GraphPad Prism 10. Multi-group comparisons were conducted using ordinary two-way ANOVA with Tukey’s multiple comparisons test or Dunnett’s correction. Error bars indicate standard deviation for all *in vivo* immune data and standard error of the mean in all release data.

## Acknowledgements

This work was supported by the National Institutes of Health grants R21AI185779 and R35GM143101 and the National Science Foundation Graduate Research Fellowship Award 2236422. The content is solely the responsibility of the authors and does not necessarily represent the official views of the National Institutes of Health. Any opinions, findings, and conclusions or recommendations expressed in this material are those of the author(s) and do not necessarily reflect the views of the National Science Foundation. The authors would like to thank Erin Euliano for her advice and guidance on this project, as well as Kate Mischlich, Samuel Wu, Anushka Agrawal, and Bess Glenn for their aid. The authors would also like to thank Rebecca Richards-Kortum for the use of her SciFLEXARRAYER S3 picoliter dispensing machine. Figure 1A-D was created in BioRender. Kunkel, A (2027). BioRender.com/0vzbt2h. This work was performed in part using resources of the Shared Equipment Authority at Rice University (https://research.rice.edu/sea/).

## Author contributions

**Alyssa A. Kunkel:** Conceptualization; investigation; methodology; validation; visualization; data collection; data analysis; project administration; writing - original draft and editing**. Emily M. Henrich:** Investigation; methodology; validation; data collection; writing - review and editing. **Marina H. Yu**: Investigation; methodology; validation; data collection; writing - review and editing. **Ruhi Rachakonda**: Investigation; data collection. **Tyler P. Graf**: Methodology. **Bian Jang**: Investigation. **Chia-Chien Hsu**: Data collection. **Katherine H. Chen**: Data Collection. **Kevin J. McHugh**: Conceptualization; writing - review and editing; funding acquisition; supervision; project administration; resources.

