## Extended data file for "Exponential Antigen Release from Microparticles Mimics Natural Infection Kinetics and Drives Potent Immune Amplification"

**Extended data table 1:** Seal times and distances for both the original and small geometries at 125°C for each PLGA composition.

| Polymer | Geometry | Base distance from heat source (μm) | Seal time (seconds) |
| --- | --- | --- | --- |
| PLGA 1 | Original | 1000 | 8 |
| PLGA 1 | Small | 400 | 1 |
| Blend 1 | Original | 1000 | 11 |
| Blend 1 | Small | 400 | 2 |
| Blend 2 | Original | 1000 | 18 |
| Blend 2 | Small | 400 | 3 |
| PLGA 2 | Original | 1000 | 22 |
| PLGA 2 | Small | 400 | 5 |
| Blend 3 | Original | 1000 | 28 |
| Blend 3 | Small | 400 | 9 |
| Blend 4 | Original | 1000 | 35 |
| Blend 4 | Small | 400 | 10 |
| PLGA 3 | Original | 1000 | 50 |
| PLGA 3 | Small | 400 | 15 |

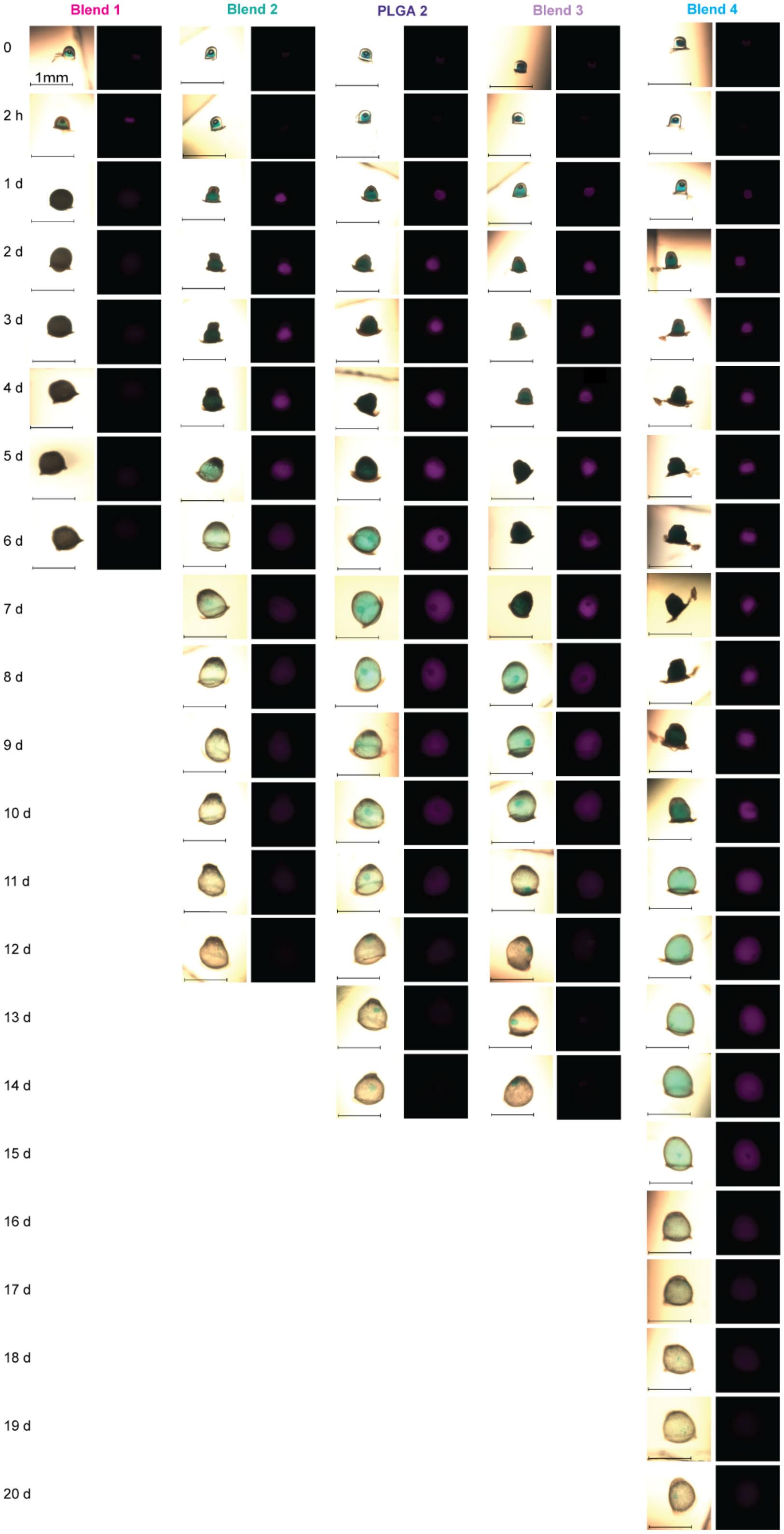


**Extended data figure 1:** Light and fluorescence microscopy images collected each day of release for each PLGA composition filled with the respective amount of OVA and excipient from fig. 4.

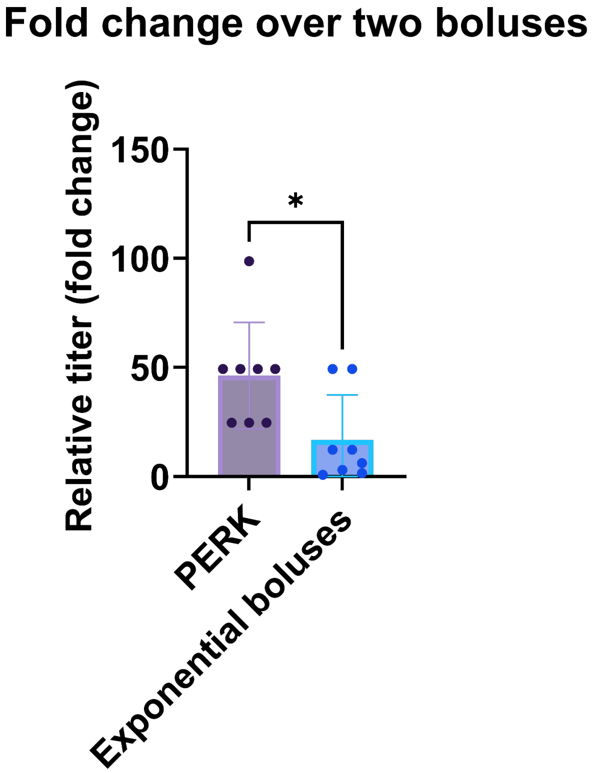


**Extended data figure 2:** Comparison of the fold-change increase in anti-OVA antibody titers 12 weeks after initial OVA injection elicited by the PERK and exponential boluses compared to the two boluses group. Statistical analysis was performed in GraphPad Prism 10 using a Welch’s t-test. *$p<0.05$.

**Extended data table 2:** Antibodies and stains used for flow cytometry on cells isolated from inguinal lymph nodes.

| Antibody/Stain | Fluorophore | Company | Product Number | Volume per 1 Million Cells (µL) |
| --- | --- | --- | --- | --- |
| Anti-CD45 | PE/Fire 810 | BioLegend | 103189 | 1 |
| Anti-CD45 | AlexaFluor 594 | BioLegend | 103144 | 0.4 |
| Anti-CD3 | AlexaFluor 700 | BioLegend | 100216 | 1.9 |
| Anti-CD19 | Brilliant Violet 421 | BioLegend | 115538 | 5 |
| Anti-CD11c | BB515 | BD Biosciences | 565586 | 1 |
| Anti-GL7 | PE | BioLegend | 144607 | 2.25 |
| Anti-CD95 | PE/Dazzle 594 | BioLegend | 152625 | 1 |
| Anti-$H\text{-}2K^b$ bound to SIINFEKL | APC | BioLegend | 141606 | 4.75 |
| Anti-CD4 | AlexaFluor 488 | BioLegend | 100529 | 0.4 |
| Anti-CD62L | PE/Fire 810 | BioLegend | 161205 | 1 |
| Anti-CD44 | Pacific Blue | BioLegend | 156006 | 0.9 |
| Anti-CD185 (CXCR5) | APC | BioLegend | 145506 | 1 |
| Anti-CD279 (PD-1) | PE | BioLegend | 135206 | 4.75 |
| LIVE/DEAD Fixable Violet Stain | N/A | ThermoFisher | L34963 | 1 |

**Extended data table 3:** Antibodies and stains used for immunofluorescence imaging of iliac lymph nodes.

| Antibody/Stain | Fluorophore | Company | Product Number | Concentration in SuperBlock (µg/mL) |
| --- | --- | --- | --- | --- |
| Anti-CD45R/BB220 | AlexaFluor 488 | BioLegend | 103225 | 5 |
| Anti-CD3 | Spark YG 570 | BioLegend | 100266 | 5 |
| Anti-GL7 | AlexaFluor 647 | BioLegend | 144606 | 5 |
| Ovalbumin | Cy7 (labeled internally) | Sigma-Aldrich | A5503-10G | 25 |
| Anti-CD169 (Siglec-1) | AlexaFluor 594 | BioLegend | 142416 | 5 |
| Anti-Ki-67 | eFluor 570 | Invitrogen | 41-5698-82 | 2 |

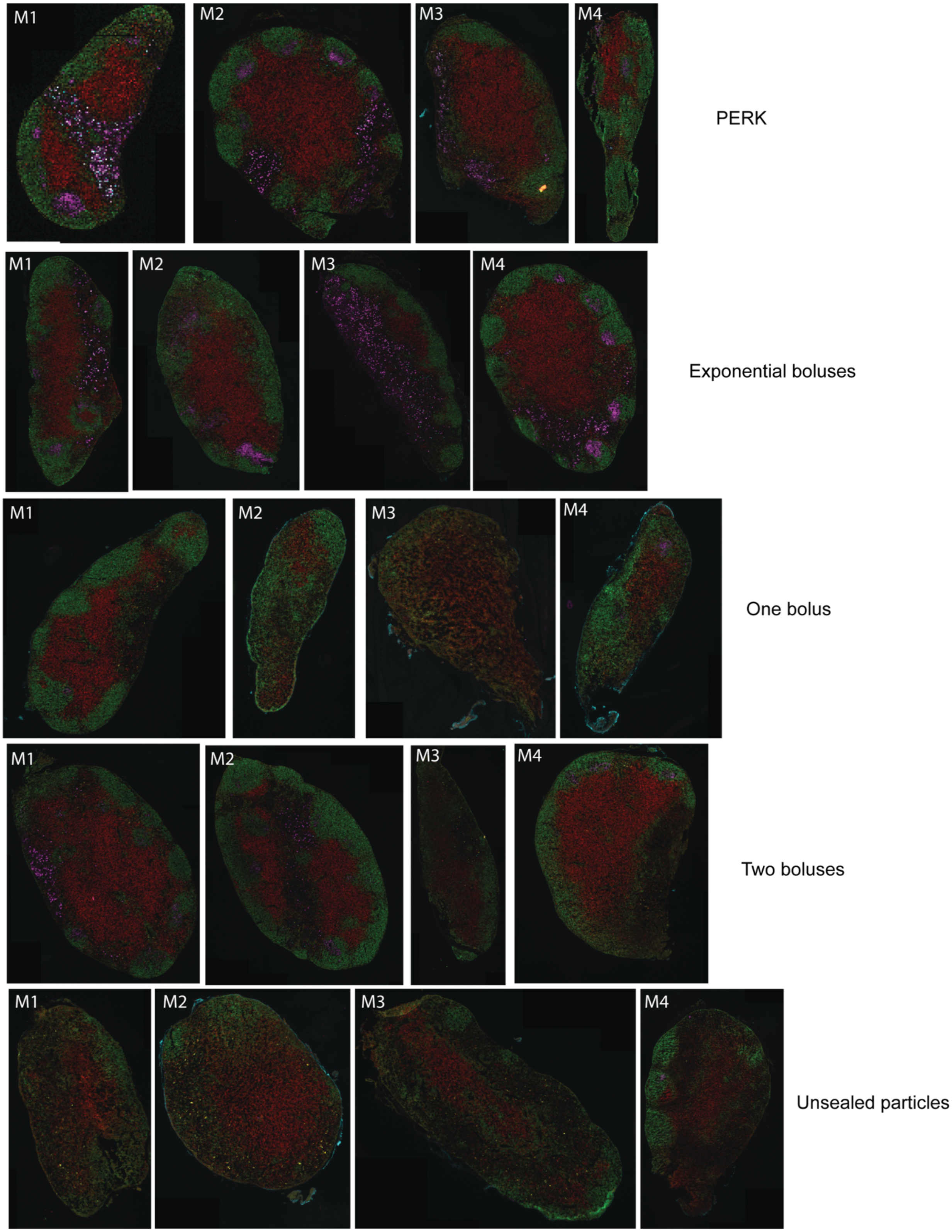


**Extended data figure 3:** Fluorescence microscopy images of iliac lymph nodes collected from mice in each experimental group and stained for BB220 (green), CD3 (red), GL7 (pink) and anti-OVA antibodies (cyan). Images were stitched together using Fiji ImageJ.[89]

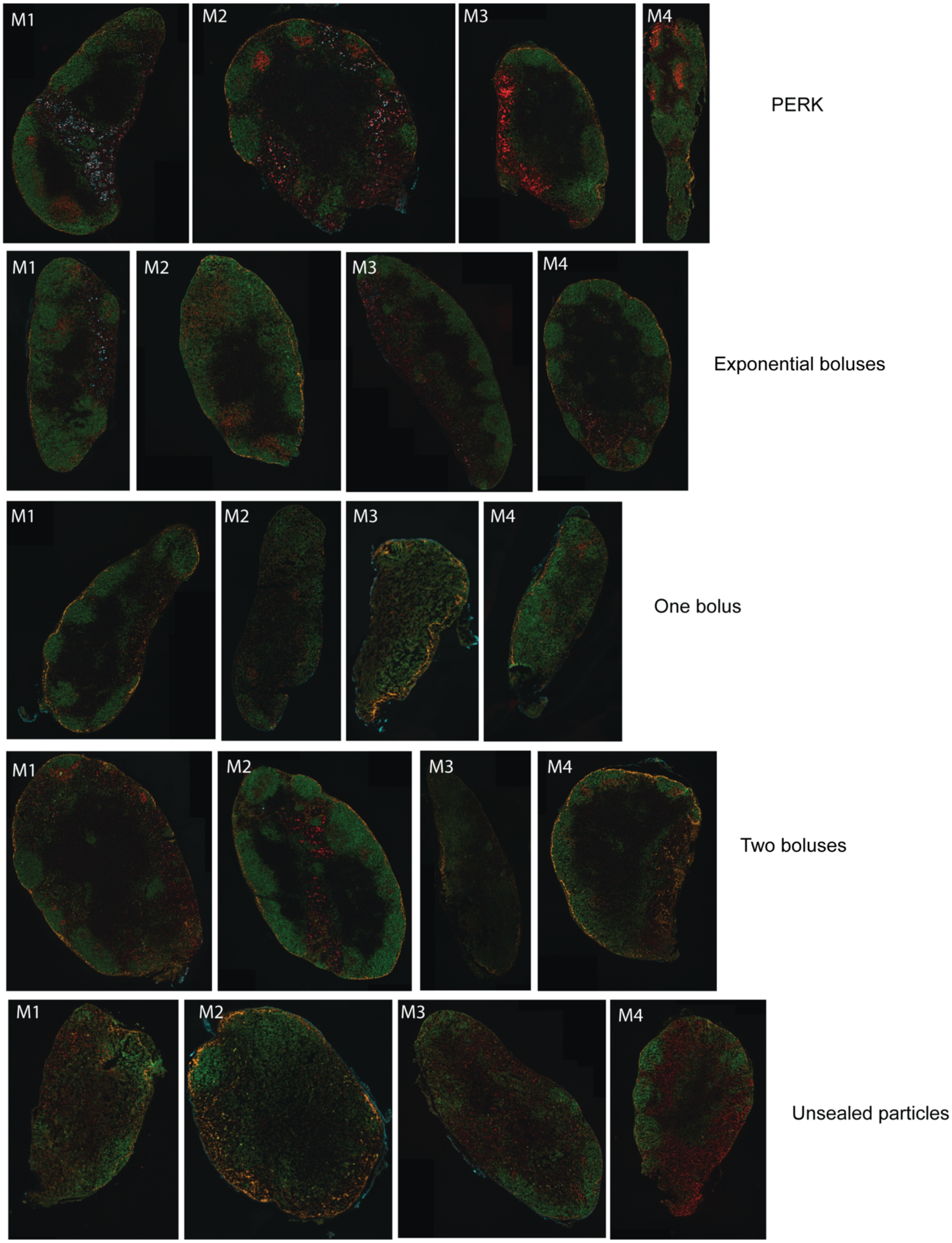



**Extended data figure 4:** Fluorescence microscopy images of iliac lymph nodes collected from mice in each experimental group and stained for BB220 (Green), Ki-67 (red), CD169 (orange), and anti-OVA antibodies (cyan). Images were stitched together using Fiji ImageJ.[89]
